# csDAM: Cosine similarity-based discriminative analysis of mixtures

**DOI:** 10.64898/2026.12.03.769856

**Authors:** Dongping Du, David M. Herrington, Guoqiang Yu, Yue Wang, Yizhi Wang

**Affiliations:** Department of Electrical and Computer Engineering, Virginia Polytechnic Institute and State University, Arlington, VA, USA; Department of Internal Medicine, Wake Forest University, Winston-Salem, NC, USA; Department of Automation, Tsinghua University, Beijing, China

## Abstract

**Motivation:** Reference-free deconvolution estimates cell-type proportions and cell-type-specific expression profiles from bulk transcriptomic data without requiring predefined reference signatures. Existing unsupervised methods often rely on assumptions that may not hold when cell-type proportions are similar across samples and cell types share overlapping expression profiles, reducing the accuracy of cell-type proportion estimates.

**Results:** We introduce csDAM, a cosine similarity–based reference-free deconvolution method that identifies informative gene expression patterns to estimate cell-type proportions. By exploiting a theoretically established monotonic relationship between gene specificity and cosine similarity, csDAM selects representative expression patterns to estimate the underlying components and their proportions. Simulation studies demonstrate that csDAM achieves more accurate estimation of component numbers and proportions than the compared reference-free methods, particularly under highly mixed conditions, while substantially reducing computational time. Application to human coronary artery proteomic data identifies biologically interpretable components associated with distinct cell populations, functional pathways, and disease progression, and provides improved resolution of inflammatory programs.

**Availability and implementation:** csDAM is freely available at https://github.com/niccolodpdu/csDAM

**Supplementary information:** Supplementary information is available at Bioinformatics online.

## 1. Introduction

Reference-free deconvolution aims to estimate cell-type proportions and cell-type–specific expression profiles from bulk transcriptomic data without requiring predefined reference signatures (Houseman, Kile et al. 2016, Li and Wu 2019). By resolving mixed bulk measurements into their underlying cellular components, deconvolution enables downstream analyses of cell-type composition, cell-type–specific molecular programs, and disease-associated cellular dynamics. Under the standard linear mixing model, the observed expression matrix *X* is decomposed into a mixing matrix *A*, representing cell-type proportions across samples, and a source matrix *S*, representing cell-type–specific expression (Kuhn, Thu et al. 2011, Hart, Sheftel et al. 2015, Wang, Hoffman et al. 2016).

Existing unsupervised deconvolution methods typically rely on structural assumptions to ensure recoverability of the latent mixing matrix. Convex analysis–based approaches require well-ground points for each latent source (Chan, Ma et al. 2008, Chen, Wu et al. 2020, Wu, Du et al. 2024), while non-negative matrix factorization (NMF)–based methods establish recoverability under conditions such as separability and sufficiently spread sources (Donoho and Stodden 2003, Laurberg, Christensen et al. 2008, Gillis and Luce 2014). In practice, however, these assumptions are frequently violated. Cell-type proportions can be highly similar across samples, resulting in heavily mixed bulk profiles, and expression programs across cell types are often correlated with few uniquely expressed marker genes, leading to weakly separable sources. Under such scenarios, deconvolution becomes intrinsically challenging, and the performance of existing methods often deteriorates substantially.

To address this problem, we developed csDAM, a cosine similarity–based reference-free deconvolution framework for deconvoluting highly mixed transcriptomic data with weakly separable latent cell types. csDAM formulates reference-free deconvolution as a directional recovery problem. It first evaluates the directional characteristics of individual observations using cosine similarity, groups observations with similar directional patterns, identifies representative mixing directions, and reconstructs the mixing matrix through a stepwise recovery procedure. The proposed theoretical framework provides the basis for this recovery strategy by establishing a rigorous monotonic relationship between latent gene-level specificity and observable cosine similarity patterns. Simulation studies demonstrated improved latent source number estimation, mixing matrix recovery, robustness under highly mixed conditions, and computational efficiency compared with existing reference-free methods. Application to coronary artery proteomic data recovered biologically interpretable latent features associated with distinct cell populations, functional pathways, and disease progression, while providing improved structural resolution of inflammatory programs.

## 2. Method

### 2.1 Geometric formulation of reference-free deconvolution

Reference-free deconvolution can be viewed as a geometric inverse problem under a non-negative linear mixture model. Let *X*ϵℝ^*n*⨯*p*^ denote the observed expression matrix, where *n* is the number of samples and *p* is the number of genes. We assume the standard linear mixing model *X*=*AS* where 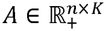 is the mixing matrix and 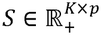 is the source matrix. The *i*-th column of *A*, denoted by *a*_*i*_, represents the mixing pattern of the *i*-th latent component across samples, while the *g*-th column of *S*, denoted by *s*_*g*_, describes the contribution of all latent components to gene *g*. Accordingly, the observed expression vector of gene *g* is

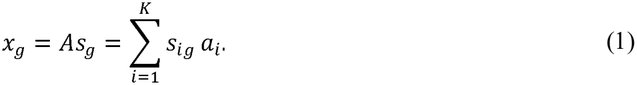

which is hereafter referred to as the observation of gene *g*. Since *S* is non-negative, every observation is a non-negative linear combination of the columns of *A*. Therefore, *x*_*g*_ belongs to *C*(*A*) where

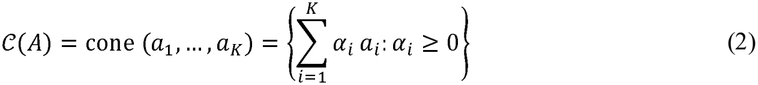

is the positive cone generated by the columns of *A*. Each observation corresponds to a point inside this cone. The columns of *A* define the cone generators, or equivalently the extreme rays, of *C*(*A*), each representing one latent mixing direction and being unique up to a positive scaling factor.

The objective of reference-free deconvolution is to recover the mixing matrix *A* from the observed matrix *X*, after which the source matrix *S* can be estimated accordingly. Geometrically, this can be interpreted as recovering the generators of the positive cone *C*(*A*), followed by estimating their corresponding scales. Under exact separability, each generator is represented by at least one observation lying on its extreme ray, allowing the cone generators to be identified directly. The following section considers the more general setting in which the cone generators are no longer directly observable.

### 2.2 Recovery under highly mixed and weakly separable mixtures

The recoverability of the cone generators is determined by two factors: the degree of sample mixing, governed by the mixing matrix *A*, and the degree of source separability, governed by the source matrix *S*. For each sample *j*, we define its sample mixing level as 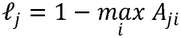. A pure sample corresponds to *ℓ*_*j*_=0, i.e., 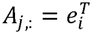 for some *i*, in which case the cone generators are directly distinguishable. We call a dataset *δ*-highly mixed if *ℓ*_*j*_ ≥ *δ* for all samples *j*. As the sample mixing level increases, the cone generators become progressively less distinguishable from the observed mixtures.

In the source matrix *S*, for each gene *g* and latent component *i*, we define its marker idealness with respect to component *i* as 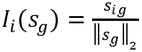, which measures the specificity of gene *g* to that component. For each latent component *i*, let *G*_*i*_ denote the set of genes with nonzero expression in component *i*. We call the source matrix *S ε*-weakly separable if 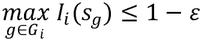 for every latent component *i*, where 0 ≤ *ε* <1. Larger values of *ε* indicate weaker source separability, implying that even the most source-specific gene for each latent source deviates substantially from an ideal marker. For *ε* >0, no observation lies exactly on an extreme ray, and observations progressively move from the cone boundary toward its interior.

Pure samples and ideal markers represent the ideal forms of separability in the mixing and source spaces, respectively. Their absence reduces the distinguishability of the cone generators and removes observations lying on the extreme rays, making direct recovery substantially more difficult. These ideal conditions closely parallel the assumptions underlying the identifiability theory of non-negative matrix factorization. In particular, Donoho and Stodden showed that exact recovery is guaranteed under the separability assumption, where every latent component is represented by at least one observation located exactly at a vertex of the latent simplex (Donoho and Stodden 2003). Under the cone formulation presented here, this assumption is equivalent to requiring an ideal marker for every latent component. Subsequent studies established alternative sufficient conditions for unique recovery without requiring exact separability, including sufficiently spread sources (Laurberg, Christensen et al. 2008), sufficiently scattered conditions (Fu, Huang et al. 2018), and minimum-volume formulations (Lin, Ma et al. 2015, Fu, Huang et al. 2016). More recently, the notion of partial identifiability was introduced to characterize situations in which only a subset of the latent generators remains uniquely identifiable when full uniqueness is unattainable (Gillis and Rajkó 2023). Although these formulations differ substantially, they all seek to establish conditions under which the latent generators remain fully or partially identifiable.

Under highly mixed and weakly separable conditions, however, standard separability-based guarantees may no longer apply, while the conditions required by alternative identifiability results may also become difficult to satisfy. Rather than introducing additional assumptions to guarantee uniqueness, we investigate whether the observed data preserve geometric information that can be exploited to estimate the underlying mixing directions accurately, even when exact recovery cannot be guaranteed.

### 2.3 Directional relationship between observations and cone generators

Under highly mixed and weakly separable conditions, although the cone generators are no longer directly identifiable, observations retain a directional relationship with the underlying cone generators. Specifically, observations with higher marker idealness remain closer to the corresponding cone generator than observations with lower marker idealness. This relationship can be expressed as

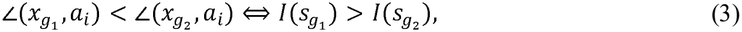

indicating that observations closer to the cone generator correspond to genes with higher marker idealness and therefore provide better approximations to the latent generator.

Since marker idealness is defined on the unobserved source matrix *S*, it cannot be evaluated directly. To estimate this ordering from the observed data, we compare each observation with a family of binary reference directions. For each observation *x*_*g*_, let 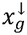 denote its entries sorted in descending order. For each support size *k*, define the binary reference direction *b*_*k*_ and its corresponding cosine similarity with 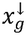 as

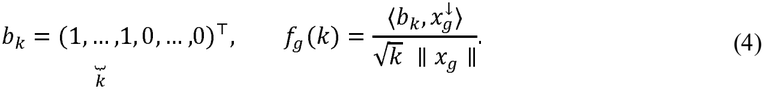

For each observation,

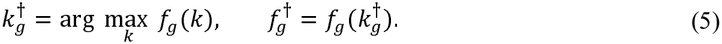

Under the proposed projection condition on the mixing matrix (Supplementary Note S1), cosine similarity preserves the latent ordering induced by marker idealness. Specifically, for any two genes whose dominant latent component is *i*,

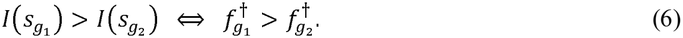

The proof is provided in Supplementary Information. Under the proposed projection condition, this equivalence establishes that the latent ordering of marker idealness can be recovered directly from the observable cosine scores. Combining Eq. (3) with Eq. (6), ranking observations by cosine score is equivalent to ranking them by their directional proximity to the corresponding cone generators. Consequently, the highest-scoring observations provide the closest available approximations to the latent generators.

### 2.4 Algorithms and workflow

Based on the theoretical framework described above, csDAM identifies representative mixing directions through the workflow summarized in Figure 1. Starting from the observation matrix, the algorithm progressively extracts directional information from individual observations, estimates candidate cone generators, selects representative mixing directions, and reconstructs the mixing matrix by non-negative least squares (NNLS).

**Figure 1.**
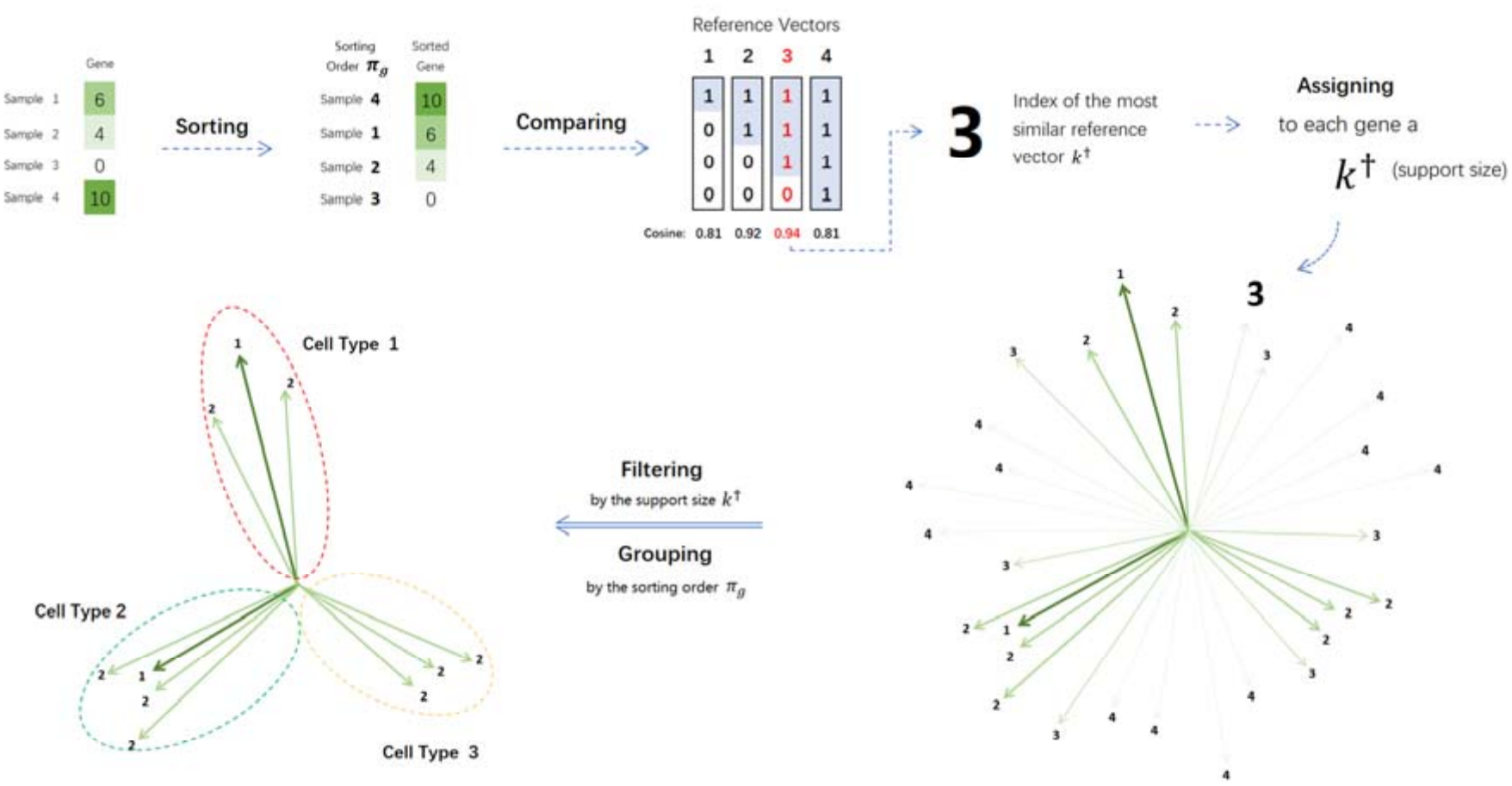
Overview of the csDAM algorithms and workflow. Each observation is first sorted in descending order across samples to obtain its sample ranking and corresponding permutation (Sorting). The sorted observation is then compared with a family of binary reference vectors of increasing support size using cosine similarity (Comparing). The support size corresponding to the maximum cosine score is assigned to each observation (Assigning), providing both an optimal support size and a cosine score. Observations with diffuse expression patterns are removed according to the estimated support size (Filtering). The remaining observations are grouped according to their dominant sample ordering (Grouping), producing candidate directions that approximate the generators of the observation cone. Representative directions are subsequently selected by maximizing angular separation among candidate groups and are assembled into the mixing matrix after non-negative least-squares (NNLS) rescaling. Finally, the recovered mixing matrix is used to estimate the latent source matrix.

To characterize the directional pattern of each observation independently of sample ordering, the expression values of every observation are first sorted in descending order to obtain the reordered observation together with its sample permutation (**Figure 1, Sorting**). The reordered observation is subsequently compared with a family of binary reference vectors using cosine similarity (**Figure 1, Comparing**). Rather than assuming a predefined support size, csDAM evaluates all candidate support sizes and assigns to each observation both the optimal support size and the corresponding optimal cosine score (**Figure 1, Assigning**). The cosine score provides a quantitative measure of directional similarity, whereas the optimal support size describes how concentrated the observation is across samples. Based on the ordering relationship in Eq. (8), observations with larger cosine scores provide better approximations to the latent cone generators.

To retain observations carrying the strongest directional information, observations with large are removed before subsequent analysis (**Figure 1, Filtering**). A large support size indicates that expression is distributed across many samples rather than concentrated around a particular latent direction, making these observations less informative for estimating cone generators. This filtering step substantially reduces the number of observations entering the following stages while preserving those most likely to represent distinct mixing directions.

To estimate candidate cone generators, the remaining observations are grouped according to their sample permutations *π*_*g*_ (**Figure 1, Grouping**). Observations sharing similar permutations exhibit similar dominant samples and therefore tend to align along the same direction in the observation cone. Small groups are discarded to improve robustness. Within each retained group, observations are ranked by increasing 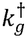, with ties resolved by decreasing 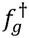. The highest-ranked observations are subsequently used to estimate one candidate cone generator for each group, thereby reducing a large collection of individual observations to a compact set of representative directional candidates.

Because multiple candidate generators may still correspond to the same latent component, representative directions are selected in angular space using a greedy farthest-first strategy that maximizes the minimum cosine distance among the selected candidates. This strategy favors geometrically distinct directions while avoiding redundant candidates with similar orientations. Finally, the selected directions are assembled into the estimated mixing matrix and rescaled by NNLS to satisfy the normalization constraint of the linear mixing model. Since the directional structure has already been determined before this step, NNLS only estimates the scaling coefficients without altering the recovered mixing directions. The resulting mixing matrix is subsequently used to estimate the corresponding source matrix.

## 3. Validation and Application of csDAM

### 3.1 Validation on simulation and benchmark data

To evaluate the robustness of csDAM under highly mixed and weakly separable conditions, we conducted simulation studies using experimentally derived single-cell RNA-seq data from the human atherosclerosis atlas reported by Bleckwehl *et al*. The cell-type–specific expression matrix comprised 11 representative vascular and immune cell types with preserved transcriptional similarities between biologically related populations, resulting in realistic weakly separable source structures. Bulk expression matrices were generated under the standard linear mixing model using Dirichlet-distributed mixing proportions across different mixing levels.

We compared csDAM with seven representative reference-free deconvolution methods, including TOAST, RefFreeEWAS, CAM3.0, PREDE, MeDeCom, EDec, and Linseed. Performance was evaluated using four complementary criteria: (i) mean absolute error (MAE) for latent source number estimation, (ii) root mean square error (RMSE) of the estimated mixing matrix, (iii) column-wise correlation with the ground truth, and (iv) computation time.

Across all simulation settings, csDAM consistently estimated the correct number of latent sources with the lowest MAE among methods supporting reference-free source number estimation (**Supplementary Table 1**). For mixing matrix recovery, csDAM achieved the lowest RMSE (**Figure 2**; **Supplementary Table 2**) and the highest correlation] with the ground truth (**Figure 3**; **Supplementary Table 3**), while maintaining stable performance as sample mixing became increasingly uniform. In contrast, most competing methods exhibited progressively degraded accuracy under highly mixed conditions. csDAM also required substantially less computation time than existing approaches (**Supplementary Table 4**), demonstrating accurate, robust, and computationally efficient deconvolution under challenging mixing scenarios.

**Figure 2.**
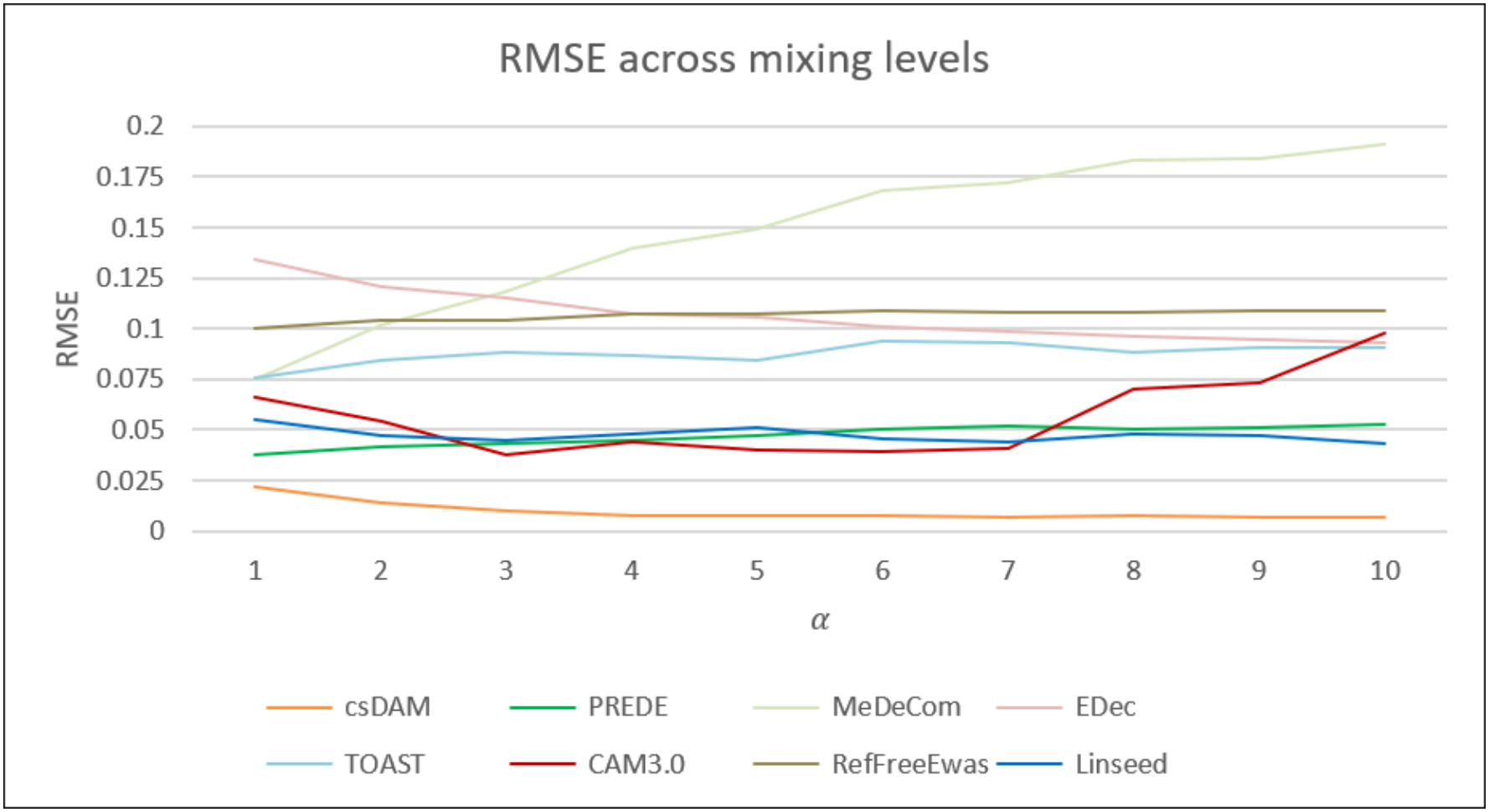
RMSE across mixing levels. Root mean square error (RMSE) of the estimated mixing matrix across Dirichlet concentration parameters. csDAM maintains consistently low error across all settings, whereas several competing methods exhibit increased error as mixing intensifies.

**Figure 3.**
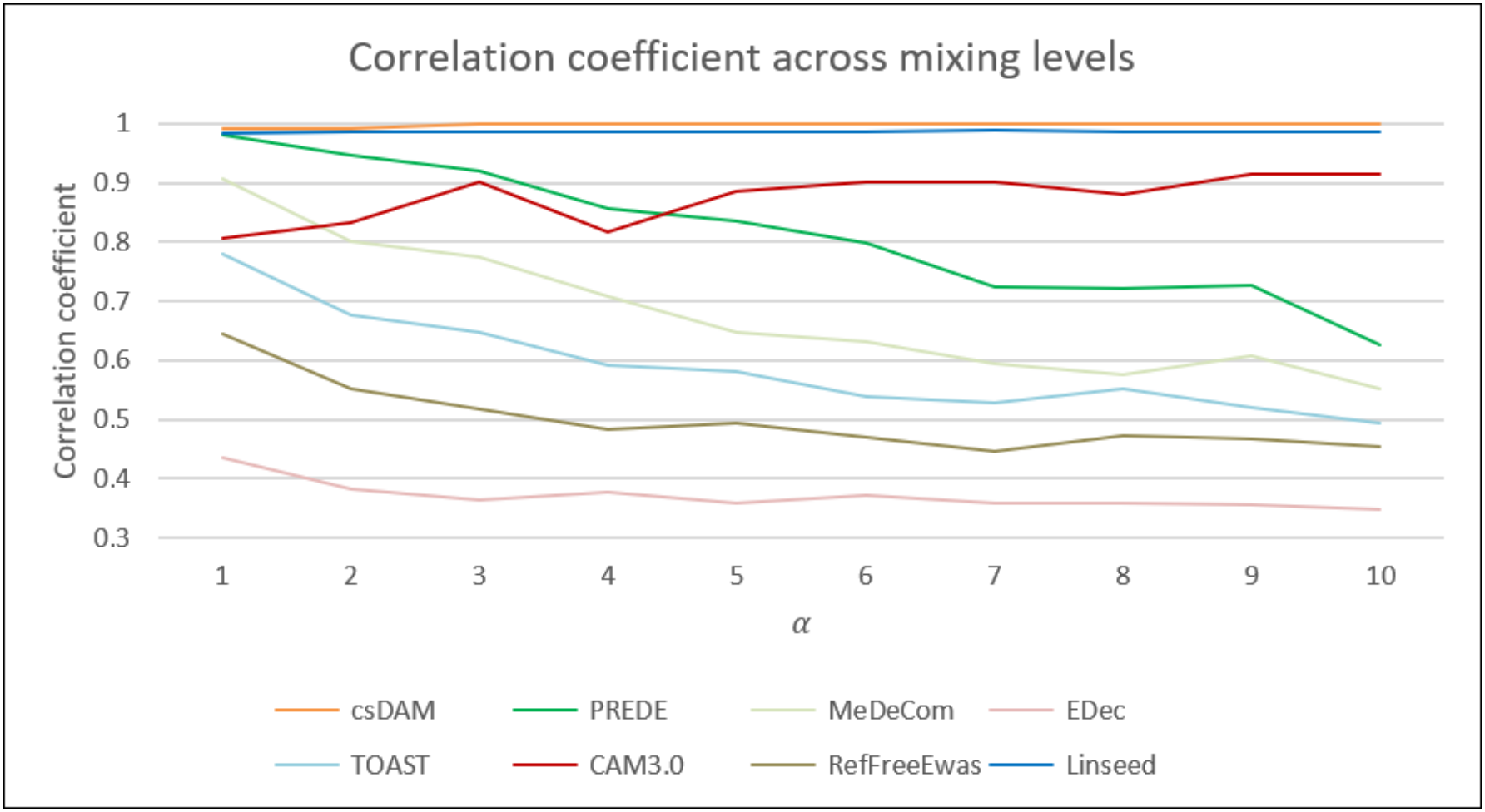
Correlation coefficient across mixing levels. Correlation coefficients between the estimated and true mixing matrices across Dirichlet concentration parameters. csDAM maintains consistently high correlation across all settings, whereas several competing methods show reduced agreement as mixing increases.

### 3.2 Application of csDAM to Human Coronary Artery Disease Proteomic Data

To evaluate the practical applicability of csDAM, we re-analyzed a human coronary artery proteomic dataset originally reported by Parker *et al*., (Parker, Mao et al. 2024) who applied CAM to identify progression-associated latent molecular programs during coronary atherosclerosis. This dataset provides an ideal benchmark because the underlying biological programs have been extensively characterized, allowing us to assess whether csDAM can recover these programs without prior knowledge while potentially providing improved structural resolution.

The dataset comprised 127 coronary artery samples spanning four pathological stages, including normal artery (NL), fatty streak (FS), fibrous plaque (FP), and complex fibrous plaque (FC), together with 2,031 quantified proteins. Following the preprocessing procedure described in the original study, csDAM was applied to perform fully reference-free latent feature decomposition with the number of latent features determined automatically. For each latent feature (LF), the top 100 signature proteins identified by COT were used for downstream cell-type enrichment, pathway enrichment, and progression analyses.

Bars represent −log10(*P*) values for enrichment significance. Distinct latent features exhibit enrichment for different cardiovascular and immune cell populations.

We first examined whether the latent features recovered by csDAM correspond to biologically meaningful cellular populations. WebCSEA analysis revealed distinct cell-type associations for each latent feature (**Figure 4**). LF3 was predominantly enriched in macrophages, stromal cells, monocytes, and fibroblasts, indicating an inflammatory-associated program. LF5 showed enrichment in B cells, plasma cells, and endothelial cells, whereas LF6 and LF7 were strongly associated with smooth muscle cells and pericytes. These enrichment patterns demonstrate that the latent features recovered by csDAM represent biologically interpretable cellular programs.

**Figure 4.**
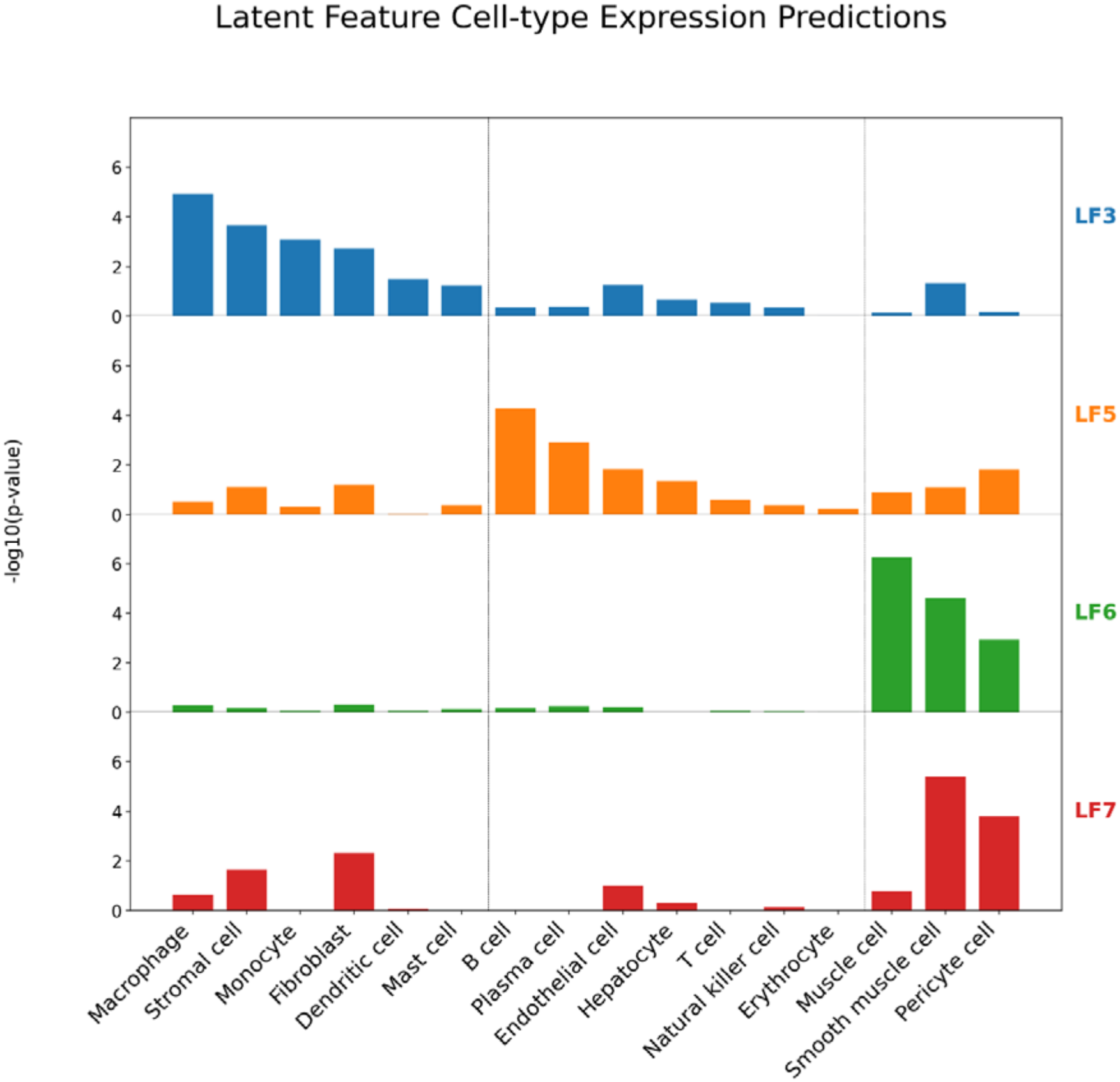
Cell-type enrichment of csDAM-derived latent features. Cell-type enrichment analysis was performed using WebCSEA (Dai, Hu et al. 2022) on the top 100 signature proteins of each latent feature.

To characterize the biological functions represented by each latent feature, Reactome pathway enrichment analysis was performed (**Figure 5**). LF3 and LF5 were enriched for immune- and platelet-associated pathways, including innate immune system and complement cascade. LF6 showed strong enrichment for mitochondrial metabolism and respiratory electron transport, whereas LF7 was enriched for extracellular matrix organization and integrin-mediated interactions. Together with the cell-type enrichment results, these findings establish distinct functional identities for the latent features recovered by csDAM.

**Figure 5.**
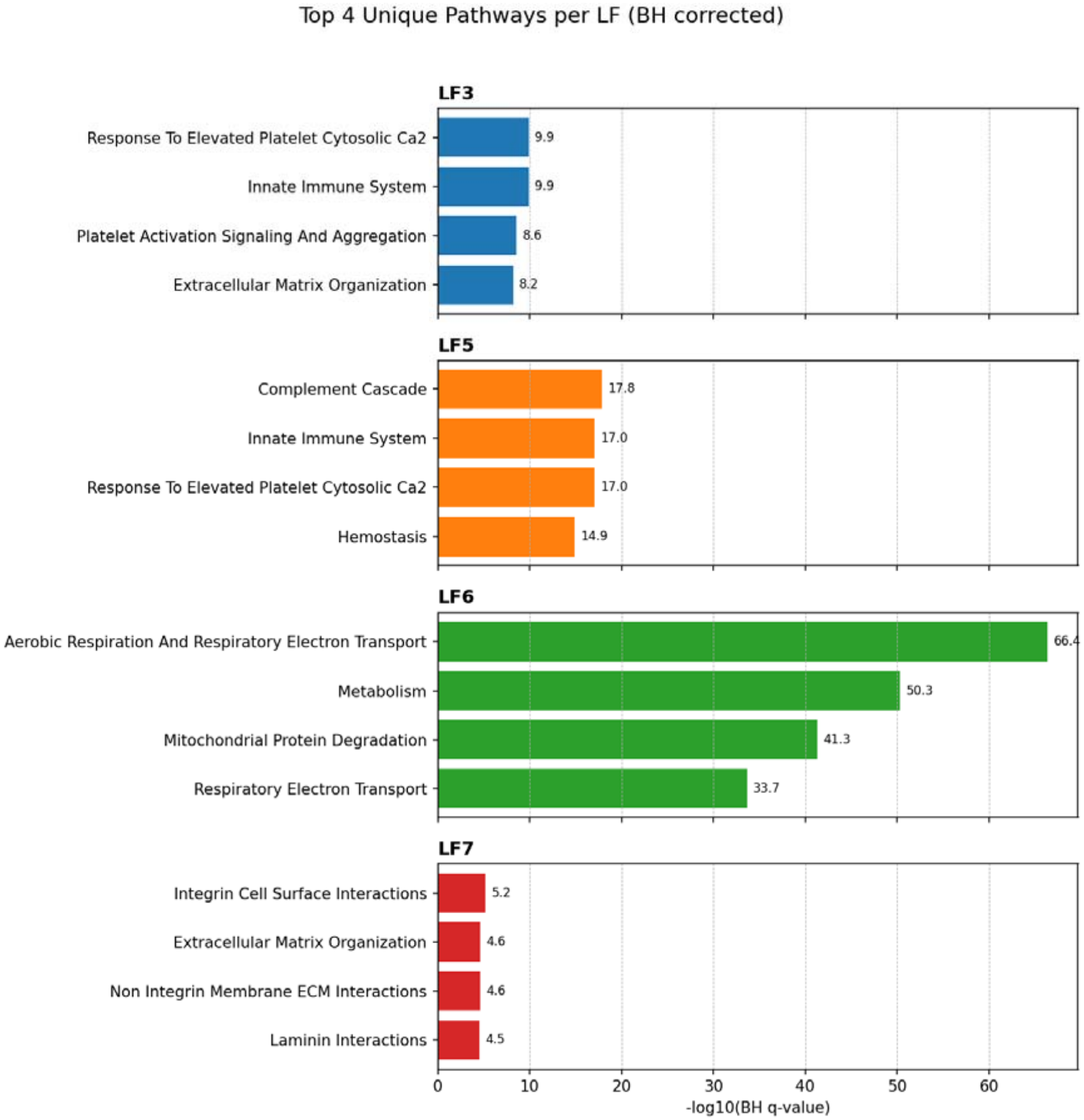
Reactome pathway enrichment of csDAM-derived latent features. Reactome pathway enrichment analysis was performed using the top 100 signature proteins of each latent feature. The top four unique pathways are shown for each latent feature. Bars represent −log10(BH-adjusted *q*-values).

We next examined whether the recovered latent features were associated with pathological progression. Across pathological classes (**Figure 6**), LF3 showed an overall increase from normal arteries to advanced lesions, whereas LF6 progressively decreased with disease severity. LF7 exhibited stage-dependent variation with an overall decline in advanced lesions, while LF5 showed moderate changes across pathological stages. These results demonstrate that the latent features identified by csDAM undergo systematic remodeling during coronary atherosclerosis progression.

**Figure 6.**
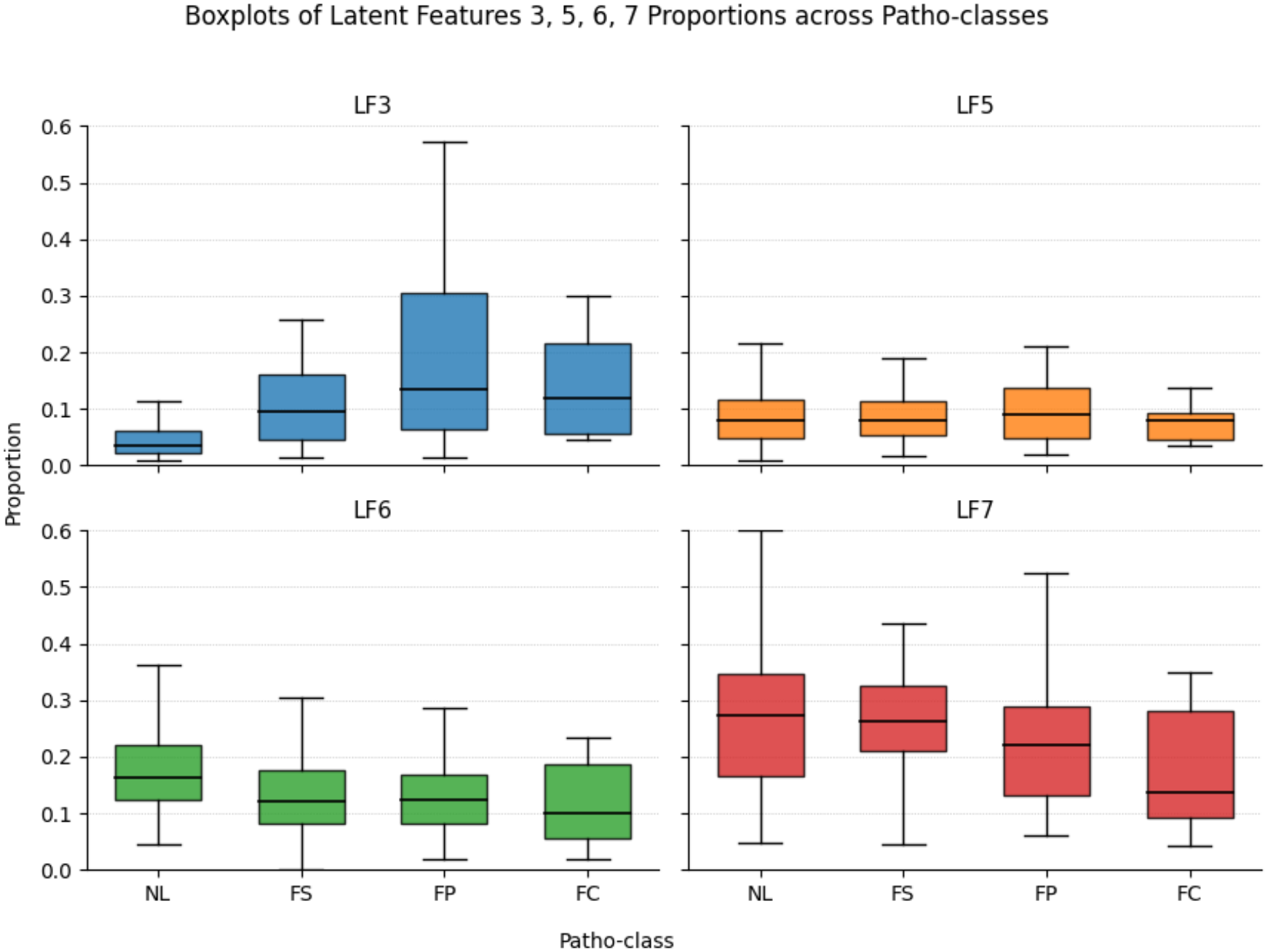
Distribution of csDAM-derived latent feature proportions across pathological classes. Boxplots show latent feature proportions estimated by csDAM across the four pathological stages (NL, FS, FP, and FC). Boxes indicate the interquartile range with median values, and whiskers denote the full data range.

To further characterize continuous disease progression beyond discrete pathological stages, we examined latent feature dynamics along the PHATE-derived molecular progression trajectory reported by Parker *et al*. (**Figure 7**). The first PHATE dimension was used as a continuous progression score to order samples, and latent feature proportions estimated by csDAM were normalized to sum to one within each sample. Samples were partitioned into ten equally populated bins to summarize progression-associated trends while reducing sample-level variability. LF3 increased continuously along the trajectory, whereas LF6 and LF7 exhibited progressive declines. LF5 displayed a transient increase followed by partial recovery, suggesting dynamic remodeling during intermediate disease stages. These continuous trends extend the pathological stage analysis by demonstrating that the latent mixing directions recovered by csDAM evolve progressively throughout coronary atherosclerosis.

**Figure 7.**
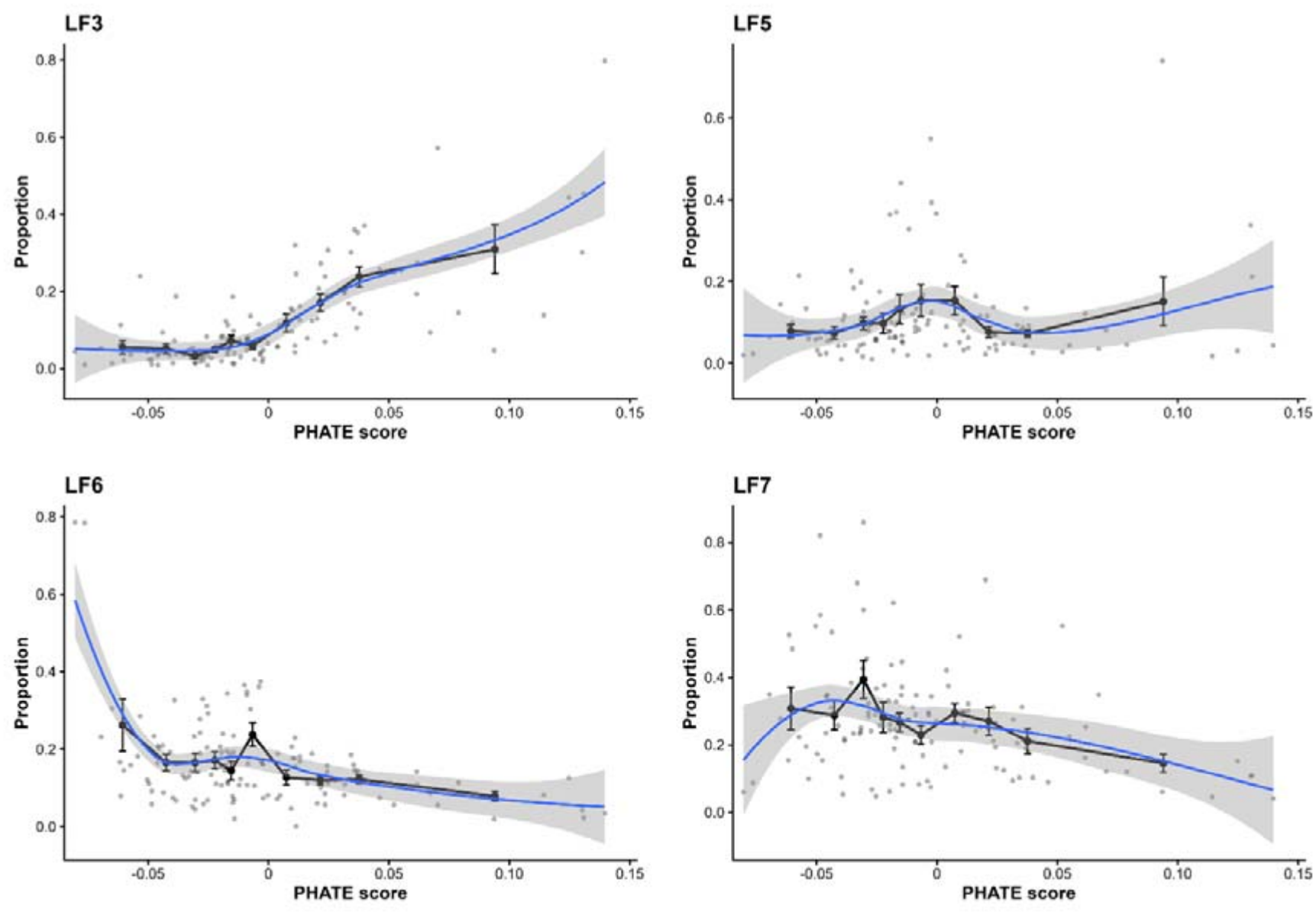
Dynamic changes of csDAM-derived latent features along PHATE-defined disease progression. Samples were ordered according to increasing PHATE score and partitioned into ten equally populated bins. Black points and error bars represent the mean ± standard error within each bin, gray points denote individual samples, and the blue curve shows LOESS regression with its 95% confidence interval.

To investigate whether the progression-associated changes of the latent features were reflected at the molecular level, we examined the relationship between representative marker proteins and the PHATE-derived disease progression score (**Figure 8**). Marker proteins associated with LF3 were consistently positively correlated with disease progression, whereas most marker proteins associated with LF6 and LF7 showed negative correlations, consistent with the corresponding latent feature trajectories. Representative proteins including TNC, CTSB, and GPNMB for LF3, together with UQCRC2, DECR1, NDUFA4, and PLIN4 for LF6 and LF7, exhibited the strongest progression-associated changes. These coordinated molecular alterations provide independent molecular support for the progression dynamics recovered by csDAM.

**Figure 8.**
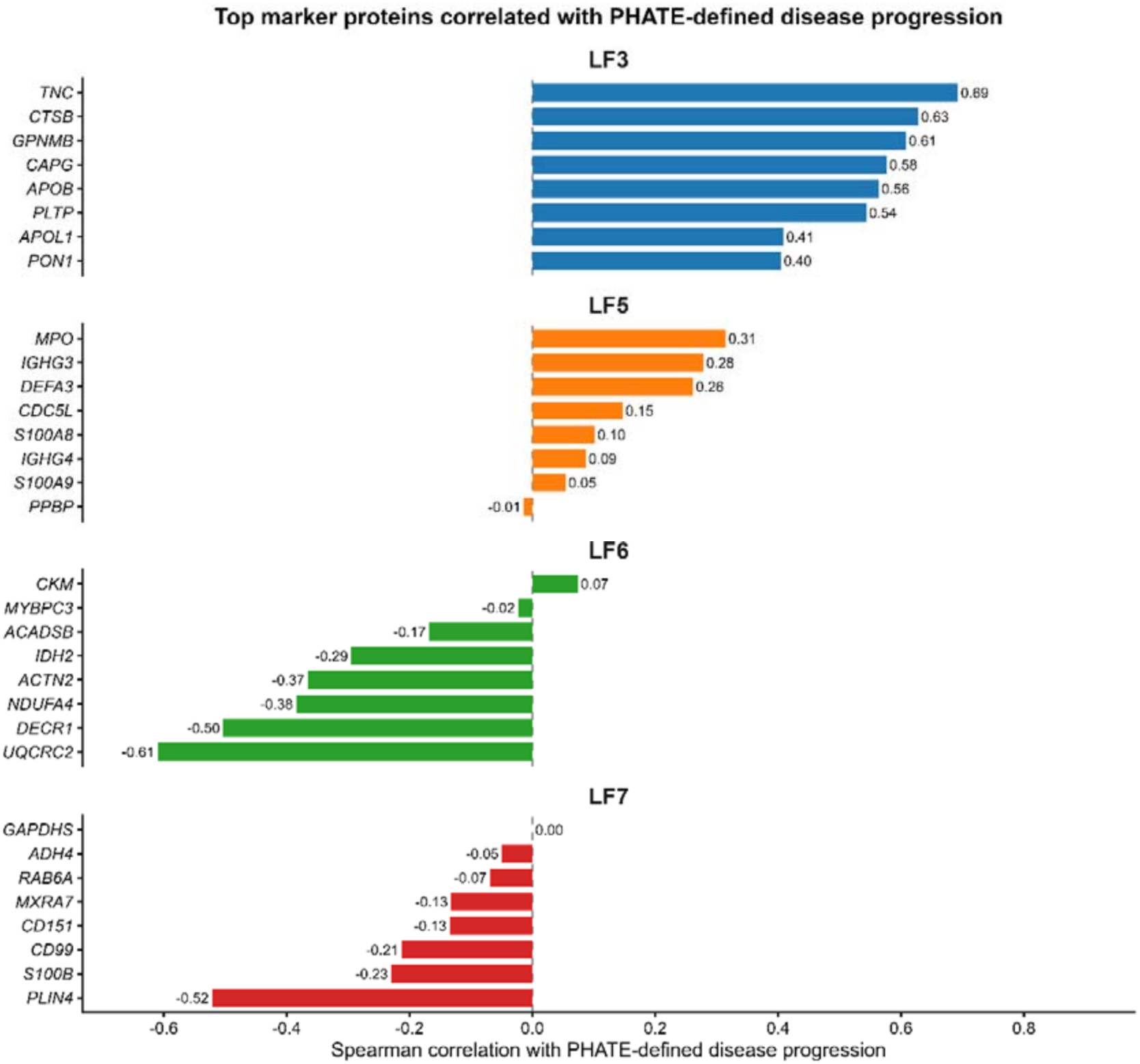
Correlation of top marker proteins with PHATE-defined disease progression. For each latent feature, the top eight marker proteins identified by COT were correlated with the PHATE-derived disease progression score using Spearman correlation. Positive values indicate increasing protein abundance along disease progression, whereas negative values indicate decreasing abundance.

Collectively, these analyses demonstrate that csDAM successfully recovers the principal biological programs previously identified by Parker *et al*. while requiring no prior knowledge of their composition or number. The recovered latent features exhibit consistent cellular specificity, functional enrichment, pathological stage dependence, continuous progression dynamics, and coordinated marker protein changes.

Compared with the original analysis, csDAM further resolves the inflammatory program into two related but distinct latent features, providing improved structural resolution while preserving biological interpretability. Together, these results demonstrate the practical applicability of csDAM for uncovering biologically meaningful latent programs from complex bulk proteomic data.

## 4. Discussion

Reference-free deconvolution becomes increasingly difficult as transcriptomic mixtures become highly mixed and weakly separable, because observations provide progressively weaker approximations to the latent mixing directions. To address this problem, we developed csDAM, a cosine-similarity-based deconvolution framework for recovering the latent mixing structure from highly mixed transcriptomic data. The proposed theoretical framework enables the identification of observations that best approximate the cone generators. The simulation studies demonstrated that csDAM consistently achieved more accurate latent source number estimation and mixing matrix recovery than existing reference-free methods while maintaining robust performance under highly mixed conditions and substantially reducing computational time. Application to coronary artery proteomic data recovered biologically interpretable latent programs associated with distinct cell populations, functional pathways, and disease progression, and further resolved the inflammatory program into two related but distinct latent features, providing improved structural resolution over the original analysis.

Recovering the latent mixing matrix becomes challenging as ideal markers are no longer available in the observed mixtures. This problem has been extensively studied in geometric matrix factorization, hyperspectral unmixing, and blind source separation, where it is commonly formulated under the absence of pure pixels or well-grounded points. These studies describe the same practical situation in which individual observations no longer provide reliable approximations to the latent mixing directions. In transcriptomic deconvolution, this is referred to as highly mixed and weakly separable mixtures where individual observations progressively lose their ability to approximate the latent mixing proportion vectors. Within the simplex formulation of NMF, Lin *et al*. introduced best pixel purity to describe the highest source dominance present in the data and uniform pixel purity to characterize the geometric distribution of abundances over the simplex (Lin, Ma et al. 2015). This distinction revealed that simplex identifiability depends on the global abundance geometry, and that exact recovery remains possible when the observed mixtures collectively constrain the geometry of the latent simplex. Using convex cone geometry, Zhu *et al*. extended the identifiability theory to situations where well-grounded points are absent (Zhu, Wang et al. 2016). They introduced the concept of maximum source dominance and proved that for each latent source, edge detection identifies the observation with the highest achievable source dominance among all observed mixtures. The lateral edges contain the observations that lie closest to the latent mixing directions, providing the best attainable approximations to the mixing matrix. Huang *et al*. introduced the sufficiently scattered condition that characterizes the geometric spread of the latent abundance vectors in the nonnegative orthant (Huang, Fu et al. 2016). They showed that identifiability is preserved when the dual cone of the abundance matrix remains sufficiently narrow, allowing the mixing matrix to be uniquely recovered without separability or minimum-volume assumptions. Geometrically, the latent mixing matrix is constrained by the collective angular distribution of the abundance vectors, which provides sufficient information to determine the cone generators uniquely.

Following the previous research, csDAM studies this recoverability problem through the geometry of the latent cone. Existing formulations establish global geometric conditions for unique recovery without pure pixels or well-grounded points. These conditions may no longer hold as mixtures become increasingly mixed and weakly separable. csDAM asks what geometric information remains preserved under these conditions and can still be exploited to estimate the mixing matrix.

csDAM addresses this question through the projection condition that describes a latent cone in which neighboring generators remain sufficiently separated in direction while each generator retains a uniquely high component. This local geometric property ensures that every generator continues to exhibit its own dominant directional characteristic when neighboring generators are correlated. Under this condition, the latent directional ordering remains preserved, allowing observations to be ranked according to their proximity to the latent generators. The highest-ranked observations therefore provide the closest attainable approximations to the generators and are used for estimating the mixing matrix. The quality of this approximation is determined by the angular distance between the closest observations and the latent generators, which depends on the separability of the source matrix. In the ideal case where every latent source contains an ideal marker, the closest approximation coincides with the generator itself. As the source vectors become weakly separable, observations move away from the cone generators toward the interior of the cone, and the angular deviation increases between the closest observations and the latent generators. Under highly mixed and weakly separable mixtures where exact recovery is no longer guaranteed, the projection condition still preserves the latent directional ordering, enabling the closest attainable approximations to the generators to be identified. csDAM therefore focuses on the geometric property that remains preserved when exact recoverability is no longer guaranteed and exploits this property to obtain the best attainable estimate of the mixing matrix.

The current framework characterizes recoverability from the geometry of the mixing matrix through the projection condition but does not explicitly characterize the source matrix. Although directional recovery empirically remains effective under highly mixed conditions, a theoretical condition describing the minimum degree of marker idealness (or pixel purity) required to preserve directional ordering has not yet been established. Extending the theory to jointly characterize the geometric properties of both the mixing and source matrices would provide a more complete understanding of the recoverability of highly mixed transcriptomic data.

The stepwise design of csDAM provides flexibility for future methodological development. For example, the current implementation groups candidate features according to shared directional ordering before selecting representative sources from the resulting groups. Alternative grouping strategies, clustering methods, or source-selection criteria could be incorporated while preserving the overall directional recovery framework. Likewise, different approaches for estimating the number of sources or reconstructing the final mixing matrix may be integrated as independent modules.

Several limitations of the current study should be acknowledged. The current implementation was developed for fully reference-free deconvolution of bulk transcriptomic data and has not been evaluated in semi-supervised settings where partial prior information is available. In addition, the framework has been validated on transcriptomic mixtures, and its applicability to other high-dimensional mixture data, such as spatial transcriptomics or multimodal omics, remains to be investigated. Future work may also explore integrating additional biological, spatial, or reference-derived constraints into the directional recovery framework to further improve robustness and broaden its applicability.

