## Supplementary Information for "csDAM: Cosine similarity-based discriminative analysis of mixtures"

### csDAM Mathematical Proof


Dongping Du


July 2026

#### 1 Introduction

Reference-free deconvolution aims to recover latent mixing components from non-negative observations without relying on external references. Under the standard linear mixture model, each observation is a non-negative combination of a set of latent generators, corresponding to the columns of the mixing matrix. Recovering these generators is therefore the central problem, since they determine the mixing matrix and subsequently enable estimation of the latent source matrix.

Classical identifiability results assume that every latent generator is directly represented by at least one observation, or equivalently, that each generator coincides with an extreme ray of the observation cone. Under highly mixed and weakly separable mixtures, however, these assumptions no longer hold. Observations are displaced from the cone boundary toward its interior, so that the latent generators cannot be recovered directly from the observed data.

Rather than seeking exact recovery under additional assumptions, this work studies whether the observed data preserve geometric information that remains consistent with the latent generators. Specifically, we investigate the directional relationship between observations and cone generators, and establish conditions under which observations can be ranked according to their directional proximity to the underlying generators.

The remainder of this supplementary note develops the mathematical foundation of this directional recovery framework. We show that a proposed cosine score induces the same ordering as the latent alignment with the underlying generator, thereby providing a principled criterion for identifying the observations that best approximate each latent direction.

#### 2 Problem Formulation

This section formulates the directional recovery problem underlying the proposed framework. We first introduce the linear mixture model and describe the geometric objective of recovering the latent mixing directions. A computable cosine score is then constructed from the observation matrix, followed by the algorithmic realization.

#### 2.1 Linear Mixture Model

Consider the non-negative linear mixture model

$$X = AS,$$

where

$$X \in \mathbb{R}^{n \times p}, \qquad A \in \mathbb{R}^{n \times r}, \qquad S \in \mathbb{R}^{r \times p}.$$

Here,

- $X$ is the observation matrix, whose columns correspond to observed features;
- $A$ is the unknown mixing matrix, whose columns represent the latent mixing directions;
- $S$ is the non-negative coefficient matrix.

Let

$$A = [a_1, \ldots, a_r],$$

where $a_i \in \mathbb{R}^n$ denotes the $i$-th latent direction.

Each observation satisfies

$$x_g = A\, s_g,$$

where $s_g \geq 0$ is the coefficient vector associated with the $g$-th observation.

The columns of $A$ generate the convex cone

$$\mathcal{C}(A) = \{As : s \geq 0\},$$

and every observation lies inside this cone.

Recovering the directions of the columns of $A$ is sufficient for subsequent estimation of the coefficient matrix $S$, and therefore constitutes the primary objective of reference-free deconvolution.

#### 2.2 Directional Recovery Problem

Under exact separability, every latent direction is represented by at least one observation located on an extreme ray of the observation cone. Consequently, recovering the generators reduces to identifying the extreme rays.

In highly mixed and weakly separable mixtures, however, this assumption no longer holds. Every observation is generally a combination of multiple latent directions, and the generators are no longer directly observed. Instead, the observations are displaced from the cone boundary toward its interior, making exact recovery of the generators impossible from the observed data alone.

Rather than recovering the latent generators directly, we reformulate the problem as a directional approximation problem. Given only the observation matrix $X$, identify the observations whose directions most closely approximate the latent generators $\{a_1, \ldots, a_r\}$. The selected observations serve as proxies for the latent directions and provide the geometric information required for downstream deconvolution.

#### 2.3 Directional Approximation

Suppose an observation

$$x_g = A\, s_g$$

is primarily associated with latent direction $a_i$. If the generator $a_i$ were known, its directional proximity could be measured directly by

$$\cos(x_g, a_i) = \frac{\langle x_g, a_i \rangle}{\|x_g\|\, \|a_i\|}.$$

However, the generators are unknown and cannot be used in practice. Consequently, the directional similarity must be estimated using only the observation matrix. The following construction introduces a computable surrogate that depends solely on the observed data while preserving the directional ordering established in the subsequent theoretical analysis.

#### 2.4 Computable Cosine Score

For each observation $x_g$, let

$$x_g^{\downarrow}$$

denote the vector obtained by sorting its entries in descending order.

For every support size

$$k \in \{1, \ldots, n\},$$

define the binary reference vector

$$b_k = (\underbrace{1, \ldots, 1}_{k}, 0, \ldots, 0)^{\top}.$$

The corresponding cosine score is defined as

$$f_g(k) = \frac{\langle b_k, x_g^{\downarrow} \rangle}{\sqrt{k}\, \|x_g\|}.$$

The optimal support size is

$$k_g^\dagger = \arg\max_k f_g(k),$$

and the corresponding cosine score is

$$f_g^\dagger = f_g(k_g^\dagger).$$

The permutation that sorts $x_g$ in descending order is denoted by

$$\pi_g.$$

The subsequent theoretical results show that, under suitable assumptions, the ordering induced by $f_g^\dagger$ is consistent with the ordering induced by the unknown latent generators.

#### 2.5 Algorithmic Framework

The proposed framework consists of four consecutive stages.

1. Compute the cosine score $(k_g^\dagger, f_g^\dagger, \pi_g)$ for every observation.
2. Group observations sharing the same dominant ordering pattern.
3. Select representative groups according to directional diversity.
4. Estimate the scaling coefficients by non-negative least squares to obtain the final approximation of the mixing directions.

Algorithms 1–5 provide the implementation details of these four stages.

**Algorithm 1:** Self-Adaptive Cosine-Top-$k$ Feature Scoring

**Input:** $X \in \mathbb{R}^{n \times p}$: non-negative observation matrix<br>
  $\tau$: threshold for filtering features by $k_g^\dagger$<br>
**Output:** Candidate features with $(k_g^\dagger, f_g^\dagger, \pi_g)$<br>
Initialize empty list: $\mathcal{R}$<br>
**for** $g = 1$ **to** $p$ **do**<br>
 $x \leftarrow X_{:,g}$<br>
 $(x^\downarrow, \pi_g) \leftarrow$ sort $x$ in descending order<br>
 **for** $k = 1$ **to** $n$ **do**<br>
  $b_k \leftarrow$ binary vector with first $k$ entries $= 1$<br>
  $f_g^{(k)} \leftarrow \dfrac{\langle b_k, x^\downarrow \rangle}{\sqrt{k} \cdot \|x^\downarrow\|}$<br>
 $k_g^\dagger \leftarrow \arg\max_k f_g^{(k)}$<br>
 $f_g^\dagger \leftarrow f_g^{(k_g^\dagger)}$<br>
 **if** $k_g^\dagger \leq \tau$ **then**<br>
  Append $(g, k_g^\dagger, f_g^\dagger, \pi_g)$ to $\mathcal{R}$<br>
**return** $\mathcal{R}$

**Algorithm 2:** Grouping Candidate Features by Prefix of $\pi_g$

**Input:** Candidate feature list $\mathcal{R}$; prefix length $t$; minimum group size $m_{\min}$

**Output:** Grouped feature sets with group IDs

Group $\mathcal{R}$ by the first $t$ entries of $\pi_g$ into groups $\{\mathcal{G}_1, \mathcal{G}_2, \dots\}$

Initialize empty list: $\mathcal{M}$

- $group\_id \leftarrow 1$

**foreach** *group* $\mathcal{G}$ *in* $\{\mathcal{G}_1, \mathcal{G}_2, \dots\}$ **do**

- **if** $|\mathcal{G}| < m_{\min}$ **then**
  - discard $\mathcal{G}$
- **else**
  - Sort $\mathcal{G}$ by ascending $k_g^\dagger$, break ties by descending $f_g^\dagger$
  - **foreach** $(g, k_g^\dagger, f_g^\dagger, \pi_g)$ *in* $\mathcal{G}$ **do**
    - Append $(g, k_g^\dagger, f_g^\dagger, \pi_g, group\_id)$ to $\mathcal{M}$
  - $group\_id \leftarrow group\_id + 1$

**return** $\mathcal{M}$

**Algorithm 3:** Selection of Representative Directions

**Input:** Grouped feature sets $\{\mathcal{G}_1, \mathcal{G}_2, \dots\}$, observation matrix $X$, number of directions $K$

**Output:** Selected groups $\mathcal{C}$

Compute the centroid of each group:

$$c_i \leftarrow \frac{1}{|\mathcal{G}_i|} \sum_{g \in \mathcal{G}_i} X_{g,:}$$

Compute pairwise cosine distances:

$$d_{ij} \leftarrow 1 - \frac{\langle c_i, c_j \rangle}{\|c_i\|_2 \|c_j\|_2}$$

Initialize selected set:

$$\mathcal{C} \leftarrow \left\{ \arg\max_i \sum_j d_{ij} \right\}$$

**while** $|\mathcal{C}| < K$ **do**

- **foreach** *group* $\mathcal{G}_i \notin \mathcal{C}$ **do**
  - $s_i \leftarrow \min_{\mathcal{G}_j \in \mathcal{C}} d_{ij}$
- $i^* \leftarrow \arg\max_i s_i$
- $\mathcal{C} \leftarrow \mathcal{C} \cup \{\mathcal{G}_{i^*}\}$

**return** $\mathcal{C}$

**Algorithm 4:** Feature Grouping, Direction Selection, and NNLS Rescaling

**Input:** Observation matrix $X$; candidate features $\mathcal{R}$; prefix length $t$; minimum group size $m_{\min}$; number of latent directions $K$

**Output:** Selected groups $\mathcal{C}$; selected features $\mathcal{M}$; scaling vector $s$; mixing matrix $A_{\text{csDAM}}$

**1. Group by prefix of** $\pi_g$

Compute $\pi_g$ for each $g \in \mathcal{R}$
Group $\mathcal{R}$ by the first $t$ entries of $\pi_g$ to obtain $\{\mathcal{G}_1, \mathcal{G}_2, \dots\}$
$\mathcal{M} \leftarrow \emptyset$, $group\_id \leftarrow 1$

- **foreach** $\mathcal{G}$ *in* $\{\mathcal{G}_1, \mathcal{G}_2, \dots\}$ **do**
  - **if** $|\mathcal{G}| < m_{\min}$ **then**
    - discard $\mathcal{G}$
  - **else**
    - Sort $\mathcal{G}$ by $(k_g^\dagger \uparrow, f_g^\dagger \downarrow)$
    - **foreach** $(g, k_g^\dagger, f_g^\dagger, \pi_g)$ *in* $\mathcal{G}$ **do**
      - Append $(g, k_g^\dagger, f_g^\dagger, \pi_g, group\_id)$ to $\mathcal{M}$
    - $group\_id \leftarrow group\_id + 1$

**2. Select representative directions**

- **foreach** *retained group* $\mathcal{G}_i$ **do**
  - $c_i \leftarrow \frac{1}{|\mathcal{G}_i|} \sum_{g \in \mathcal{G}_i} X_{g,:}$
- **foreach** $i, j$ **do**
  - $d_{ij} \leftarrow 1 - \frac{\langle c_i, c_j \rangle}{\|c_i\|_2 \|c_j\|_2}$
- $\mathcal{C} \leftarrow \left\{ \arg\max_i \sum_j d_{ij} \right\}$
- **while** $|\mathcal{C}| < K$ **do**
  - **foreach** $\mathcal{G}_i \notin \mathcal{C}$ **do**
    - $s_i \leftarrow \min_{\mathcal{G}_j \in \mathcal{C}} d_{ij}$
  - $i^* \leftarrow \arg\max_i s_i$
  - $\mathcal{C} \leftarrow \mathcal{C} \cup \{\mathcal{G}_{i^*}\}$

**3. NNLS rescaling**

- **for** $k \leftarrow 1$ **to** $|\mathcal{C}|$ **do**
  - $m_k \leftarrow$ first feature in group $\mathcal{C}_k$
  - $\mathcal{M} \leftarrow \mathcal{M} \cup \{m_k\}$
- $V \leftarrow X_{\mathcal{M},:}^\top$
- $V_{ij} \leftarrow \max(V_{ij}, 0)$ for all $i, j$
- $b \leftarrow \mathbf{1}$
- $s \leftarrow \arg\min_{u \geq 0} \|Vu - b\|_2^2$
- $A_{\text{csDAM}} \leftarrow V \operatorname{diag}(s)$
- **return** $\mathcal{M}, \mathcal{C}, s, A_{\text{csDAM}}$

**Algorithm 5:** (Optional) Automatic Selection of the Number of Directions ($K$)

**Input:** Ranked groups with scores $\{(r_i, s_i, n_i)\}_{i=1}^{L}$

**Output:** Selected number of directions $K$

**for** $i = 1$ **to** $L - 1$ **do**

Compute fold changes:

$$\Delta_s^{(i)} \leftarrow \frac{s_i}{s_{i+1}}, \quad \Delta_n^{(i)} \leftarrow \frac{n_i}{n_{i+1}}$$

Compute composite score:

$$\phi^{(i)} \leftarrow \log \Delta_s^{(i)} + \lambda \log \Delta_n^{(i)}$$

Ignore unstable early ranks (e.g., $i < i_0$)

Select the primary elbow:

$$i^* \leftarrow \arg\max_i \phi^{(i)}$$

$$K \leftarrow r_{i^*}$$

**return** $K$

### 3 Directional Monotonicity

This section establishes the theoretical foundation of the proposed cosine score. We first define directional alignment in the latent coefficient space. Under a projection condition on the mixing matrix, we prove that the proposed cosine score is strictly monotone with respect to the latent directional alignment. Consequently, the ordering induced by the observable cosine score is consistent with the ordering induced by the latent mixing directions.

**Definition 1** (Directional Alignment)**.** *Let*

$$x_g = A s_g, \qquad s_g \geq 0.$$

*For a designated latent direction* $a_i$*, define the directional alignment of the coefficient vector* $s_g$ *by*

$$\alpha_i(s_g) = \frac{s_g(i)}{\|s_g\|}.$$

*The quantity* $\alpha_i(s_g)$ *measures the alignment of* $s_g$ *with the* $i$*-th latent direction.*

**Lemma 1.** *For every nonnegative coefficient vector,*

$$0 < \alpha_i(s_g) \leq 1.$$

*Moreover,*

$$\alpha_i(s_g) = 1$$

*if and only if*

$$s_g = ue_i, \qquad u > 0.$$

*Proof.* If

$$s_g = ue_i,$$

then

$$\alpha_i(s_g) = \frac{u}{\sqrt{u^2}} = 1.$$

Otherwise,

$$s_g(i) > 0, \qquad \sum_{j \neq i} s_g(j)^2 > 0.$$

Hence

$$\|s_g\| = \sqrt{s_g(i)^2 + \sum_{j \neq i} s_g(j)^2} > s_g(i),$$

which implies

$$\alpha_i(s_g) < 1.$$

**Assumption 1** (Projection Condition)**.** *For every $j \neq i$,*

$$\frac{\langle b_{k^\dagger}^{\downarrow}, a_j \rangle}{\langle a_j, a_i \rangle} \leq \frac{\langle b_{k^\dagger}^{\downarrow}, a_i \rangle}{\|a_i\|^2}.$$

**Theorem 1** (Monotonicity of the Cosine Score)**.** *Suppose Assumption 1 holds.*

*Let*

$$x(\Delta) = A(s_0 + \Delta e_i) = x_0 + \Delta a_i, \qquad \Delta \geq 0,$$

*where*

$$x_0 = As_0, \qquad a_i = A_{:,i}.$$

*Define*

$$f(\Delta) = \frac{\langle b_{k^\dagger}^{\downarrow}, x(\Delta)\rangle}{\sqrt{k^\dagger}\,\|x(\Delta)\|}.$$

*Then*

$$f'(\Delta) > 0, \qquad \forall \Delta \geq 0.$$

*Consequently,*

$$\alpha_i(s_{g_1}) > \alpha_i(s_{g_2}) \quad \Longrightarrow \quad f_{g_1}^{\dagger} > f_{g_2}^{\dagger},$$

*where $f_g^{\dagger}$ denotes the optimal cosine score defined in Section 2.*

*Proof.* Define

$$\alpha = \frac{\langle x_0, a_i\rangle}{\|a_i\|^2}, \qquad z = x_0 - \alpha a_i.$$

Then

$$\langle z, a_i\rangle = 0,$$

and

$$x(\Delta) = (\alpha + \Delta)a_i + z.$$

Differentiating,

$$f'(\Delta) = \frac{\langle b_{k^\dagger}^{\downarrow}, a_i\rangle\|x(\Delta)\| - \langle b_{k^\dagger}^{\downarrow}, x(\Delta)\rangle\dfrac{\langle x(\Delta), a_i\rangle}{\|x(\Delta)\|}}{\sqrt{k^\dagger}\,\|x(\Delta)\|^2}.$$

Multiplying the numerator and denominator by $\|x(\Delta)\|$ gives

$$f'(\Delta) = \frac{S(\Delta)}{\sqrt{k^\dagger}\,\|x(\Delta)\|^3},$$

where

$$S(\Delta) = \langle b_{k^\dagger}^{\downarrow}, a_i\rangle\|x(\Delta)\|^2 - \langle b_{k^\dagger}^{\downarrow}, x(\Delta)\rangle\langle x(\Delta), a_i\rangle.$$

Using

$$x(\Delta) = (\alpha + \Delta)a_i + z,$$

we obtain

$$\|x(\Delta)\|^2 = (\alpha + \Delta)^2\|a_i\|^2 + \|z\|^2,$$

$$\langle b_{k^\dagger}^{\downarrow}, x(\Delta)\rangle = (\alpha + \Delta)\langle b_{k^\dagger}^{\downarrow}, a_i\rangle + \langle b_{k^\dagger}^{\downarrow}, z\rangle,$$

and

$$\langle x(\Delta), a_i \rangle = (\alpha + \Delta)\|a_i\|^2.$$

Substituting these identities into $S(\Delta)$ yields

$$S(\Delta) = \langle b^{\downarrow}_{k^\dagger}, a_i \rangle \|z\|^2 - \langle b^{\downarrow}_{k^\dagger}, z \rangle (\alpha + \Delta)\|a_i\|^2.$$

Define

$$\beta = \langle b^{\downarrow}_{k^\dagger}, z \rangle.$$

Then

$$S(\Delta) = \langle b^{\downarrow}_{k^\dagger}, a_i \rangle \|z\|^2 - \beta(\alpha + \Delta)\|a_i\|^2.$$

Therefore,

$$S(\Delta) > 0$$

for every $\Delta \geq 0$ whenever

$$\beta \leq 0.$$

Using

$$x_0 = \sum_{j=1}^{r} s_g(j) a_j,$$

we obtain

$$\alpha = \frac{\sum_{j=1}^{r} s_g(j) \langle a_j, a_i \rangle}{\|a_i\|^2}.$$

Hence

$$z = \sum_{j=1}^{r} s_g(j) \left( a_j - \frac{\langle a_j, a_i \rangle}{\|a_i\|^2} a_i \right).$$

The term corresponding to $j = i$ vanishes, so

$$z = \sum_{j \neq i} s_g(j) \left( a_j - \frac{\langle a_j, a_i \rangle}{\|a_i\|^2} a_i \right).$$

Taking the inner product with $b^{\downarrow}_{k^\dagger}$,

$$\beta = \sum_{j \neq i} s_g(j) \left( \langle b^{\downarrow}_{k^\dagger}, a_j \rangle - \frac{\langle a_j, a_i \rangle}{\|a_i\|^2} \langle b^{\downarrow}_{k^\dagger}, a_i \rangle \right).$$

Applying Assumption 1, every summand is non-positive.

Since

$$s_g(j) \geq 0,$$

it follows that

$$\beta \leq 0.$$

Therefore,

$$S(\Delta) > 0,$$

which implies

$$f'(\Delta) > 0, \qquad \forall \Delta \geq 0.$$

Consequently, $f(\Delta)$ is strictly increasing on $[0, \infty)$.

Let $s_{g_1}$ and $s_{g_2}$ be two coefficient vectors satisfying

$$\alpha_i(s_{g_1}) > \alpha_i(s_{g_2}).$$

Since the cosine score is scale invariant, both vectors may be normalized to unit norm without changing their directional ordering.

The inequality above therefore implies

$$s_{g_1}(i) > s_{g_2}(i),$$

which is equivalent to increasing the coefficient along the $i$-th latent direction.

The monotonicity of $f(\Delta)$ then gives

$$f_{g_1}^{\dagger} > f_{g_2}^{\dagger}.$$

This proves the theorem.

**Corollary 1.** *Under Assumption 1, the observable cosine score preserves the latent directional ordering.*

*Equivalently,*

$$\arg\max_g f_g^{\dagger} = \arg\max_g \alpha_i(s_g).$$

*Therefore, ranking observations by the proposed cosine score is equivalent to ranking them according to their latent directional alignment with the designated generator.*

### 4 Converse Monotonicity

The monotonicity established in Theorem 1 is reversible under the same assumptions. Consequently, the observable cosine score determines the same ordering as the latent directional alignment.

**Theorem 2** (Converse Monotonicity)**.** *Suppose Assumption 1 holds.*

*Let*

$$s_2 = s, \qquad s_1 = s + \Delta e_i,$$

*for some*

$$\Delta \in \mathbb{R},$$

*and define*

$$x(\Delta) = A(s + \Delta e_i),$$

*together with the cosine score*

$$f(\Delta) = \frac{\left\langle b_{k^\dagger}^{\downarrow}, x(\Delta) \right\rangle}{\sqrt{k^\dagger}\, \|x(\Delta)\|}.$$

*Then*

$$f(s_1) > f(s_2)$$

*implies*

$$\alpha_i(s_1) > \alpha_i(s_2).$$

*Proof.* Since Theorem 1 establishes that

$$f(\Delta)$$

is strictly increasing with respect to

$$\Delta,$$

we have

$$f(s_1) > f(s_2) \quad \Longrightarrow \quad \Delta > 0.$$

Therefore,

$$s_1(i) > s_2(i).$$

Because the cosine score is scale invariant, both coefficient vectors may be normalized to unit norm without changing their ordering. Consequently,

$$\alpha_i(s_1) = \frac{s_1(i)}{\|s_1\|} > \frac{s_2(i)}{\|s_2\|} = \alpha_i(s_2).$$

Hence the ordering induced by the cosine score uniquely determines the ordering induced by the latent directional alignment.

### 5 Optimal Support Selection

This section characterizes the optimal support selected by the proposed cosine score. Under the projection condition introduced in Assumption 1, we show that maximizing the observable cosine score is equivalent to maximizing the directional contribution of the target latent direction.

**Theorem 3** (Optimal Support Selection)**.** *Suppose Assumption 1 holds.*

*Let*

$$x = As,$$

*and define the cosine score*

$$f_g(k) = \frac{\langle b_k^{\downarrow}, x \rangle}{\sqrt{k}\,\|x\|}, \qquad k = 1, \ldots, n.$$

*Then*

$$\arg\max_k f_g(k) = \arg\max_k \frac{\langle b_k^{\downarrow}, a_i \rangle}{\sqrt{k}}.$$

*Therefore, the optimal support selected from the observations coincides with that determined by the latent generator.*

*Proof.* Since

$$\|x\|$$

does not depend on the support size $k$,

$$\arg\max_k f_g(k) = \arg\max_k \tilde{f}_g(k),$$

where

$$\tilde{f}_g(k) = \frac{\langle b_k^{\downarrow}, x \rangle}{\sqrt{k}}.$$

For arbitrary $k, k'$,

$$\tilde{f}_g(k) - \tilde{f}_g(k') = \sum_{j=1}^{r} s_g(j) \left( \frac{\langle b_k^{\downarrow}, a_j \rangle}{\sqrt{k}} - \frac{\langle b_{k'}^{\downarrow}, a_j \rangle}{\sqrt{k'}} \right).$$

Separating the contribution of the target latent direction,

$$
\begin{aligned}
\tilde{f}_g(k) - \tilde{f}_g(k') = {} & s_g(i) \left( \frac{\langle b_k^{\downarrow}, a_i \rangle}{\sqrt{k}} - \frac{\langle b_{k'}^{\downarrow}, a_i \rangle}{\sqrt{k'}} \right) \\
& + \sum_{j \neq i} s_g(j) \left( \frac{\langle b_k^{\downarrow}, a_j \rangle}{\sqrt{k}} - \frac{\langle b_{k'}^{\downarrow}, a_j \rangle}{\sqrt{k'}} \right).
\end{aligned}
$$

Applying Assumption 1,

$$
\langle b, a_j \rangle \leq \frac{\langle b, a_i \rangle}{\|a_i\|^2} \langle a_j, a_i \rangle, \qquad j \neq i,
$$

for every binary reference vector $b$. Hence,

$$
\begin{aligned}
& \frac{\langle b_k^{\downarrow}, a_j \rangle}{\sqrt{k}} - \frac{\langle b_{k'}^{\downarrow}, a_j \rangle}{\sqrt{k'}} \\
& \leq \frac{\langle a_j, a_i \rangle}{\|a_i\|^2} \left( \frac{\langle b_k^{\downarrow}, a_i \rangle}{\sqrt{k}} - \frac{\langle b_{k'}^{\downarrow}, a_i \rangle}{\sqrt{k'}} \right).
\end{aligned}
$$

Summing over $j \neq i$,

$$
\begin{aligned}
\tilde{f}_g(k) - \tilde{f}_g(k') \leq {} & \left( \frac{\langle b_k^{\downarrow}, a_i \rangle}{\sqrt{k}} - \frac{\langle b_{k'}^{\downarrow}, a_i \rangle}{\sqrt{k'}} \right) \\
& \times \left[ s_g(i) + \frac{1}{\|a_i\|^2} \sum_{j \neq i} s_g(j) \langle a_j, a_i \rangle \right].
\end{aligned}
$$

Observe that

$$
s_g(i) + \frac{1}{\|a_i\|^2} \sum_{j \neq i} s_g(j) \langle a_j, a_i \rangle = \frac{\langle x, a_i \rangle}{\|a_i\|^2} > 0.
$$

Applying the same argument with $k$ and $k'$ interchanged yields the corresponding lower bound.

Therefore,

$$
\operatorname{sign}\left( \tilde{f}_g(k) - \tilde{f}_g(k') \right) = \operatorname{sign}\left( \frac{\langle b_k^{\downarrow}, a_i \rangle}{\sqrt{k}} - \frac{\langle b_{k'}^{\downarrow}, a_i \rangle}{\sqrt{k'}} \right).
$$

Since

$$
f_g(k) = \frac{\tilde{f}_g(k)}{\|x\|},
$$

the same ordering holds for the cosine score. Therefore,

$$\arg\max_k f_g(k) = \arg\max_k \frac{\langle b_k^{\downarrow}, a_i \rangle}{\sqrt{k}}.$$

**Corollary 2.** *Under Assumption 1, the support selected by maximizing the observable cosine score coincides with the support maximizing the directional contribution of the target latent direction.*
